# *Phlpp2* Deletion Enhances Long Bone Osteoclastogenesis and Cortical Bone in Female Mice

**DOI:** 10.64898/2026.12.22.776123

**Authors:** Ismael Y. Karkache, Samuel W. Mitchell, Mitchell J. Shimak, Nole M. Robertson, Sydney N. Kiraguri, Emily F. Patterson, Emily Chavez, Elizabeth K. Vu, Juan E. Abrahante, Kim C. Mansky, Elizabeth W. Bradley

## Abstract

Skeletal homeostasis relies on tightly coupled bone resorption and formation, and dysregulated osteoclast activity alters bone mass in conditions such as osteoporosis. While the protein phosphatase PHLPP1 regulates osteoclast function and trabecular bone mass, the skeletal role of its isozyme, PHLPP2, remains poorly defined. To determine how PHLPP2 contributes to bone remodeling, we generated myeloid-targeted *Phlpp2* conditional knockout mice (*Phlpp2* cKO via *LysM-Cre*) on a C57BL/6J background and evaluated 12-week-old males and females. Micro-CT and histomorphometric analyses revealed that *Phlpp2* ablation increased femoral and tibial cortical bone mass, cortical mineral apposition rate, and bone-surface osteoclast numbers exclusively in female mice, whereas in the L5 lumbar vertebra it selectively enhanced trabecular bone volume and thickness. In vitro, female *Phlpp2*-deficient osteoclasts exhibited increased osteoclastogenesis and cell size alongside elevated AKT1 and ERK1/2 phosphorylation but displayed impaired bone-resorptive capacity. Furthermore, *Phlpp2* ablation upregulated osteoclast expression of the chemokine *Ccl7*, and conditioned media from *Phlpp2* cKO osteoclasts accelerated MC3T3-E1 pre-osteoblast migration. Collectively, these findings suggest that PHLPP2 functions as a sex- and site-specific regulator of skeletal homeostasis that coordinates osteoclast resorptive activity and paracrine osteoblast recruitment.

## 1. Introduction

Skeletal homeostasis is maintained by a tightly regulated balance between osteoclast-mediated bone resorption and osteoblast-mediated bone formation. Central to this process is the reversal phase, during which osteoclast-produced factors, such as chemokines, bone morphogenetic proteins (BMPs), and transforming growth factor-β (TGF-β), recruit osteoblast precursors to sites of bone remodeling (1). Consequently, disruptions in osteoclast differentiation, resorptive capacity, or coupling factor signaling can cause alterations in bone mass.

Bone remodeling varies substantially across both bone anatomical sites and compartments. These regional differences largely reflect the relative proportions of cortical and trabecular (cancellous) bone across the skeleton, with the appendicular skeleton enriched in cortical bone compared to the trabecular-rich axial skeleton. Accordingly, clinical and preclinical studies demonstrate that treatment, age, and sex differentially impact cortical and trabecular bone in the spine and femur (2–4). Furthermore, distinct mechanical stressors and bone marrow heterogeneity across skeletal sites also shape local bone remodeling (5–6).

Pleckstrin Homology Domain and Leucine Rich Repeat Protein Phosphatases 1/2 (PHLPP1 [SCOP, PLEKHE1, PPM3A] and PHLPP2 [PHLPPL]) are metal-dependent type 2C protein phosphatases. PHLPP1/2 are broadly expressed across cell types, including by skeletal lineage cells. These phosphatases directly target and dampen kinases such as AKT, PKC, and MAPKs that regulate osteoclast differentiation and function (7,8). Importantly, PHLPP1/2 can be specifically impaired by use of small molecule inhibitors NSC117079 and NSC45586 (9). Germline deletion of *Phlpp1* results in diminished bone mass and reduced femur length that may be attributed to impaired growth plate chondrocyte function and reduced endochondral ossification (10). In contrast, osteoblast-directed *Phlpp1* ablation did not produce a skeletal phenotype (11), but osteoclast-directed deletion revealed site- and sex-specific roles for *Phlpp1* controlling trabecular bone mass in female mice by, in part, limiting the resorption of bone by osteoclasts (12).

Compared to PHLPP1, the physiological role of PHLPP2, especially in the context of skeletal physiology, remains poorly characterized. To date, most research on *Phlpp2* focuses on its role as a tumor suppressor in several cancers such as breast cancer and multiple myeloma (13,14). Emerging skeletal evidence indicates functional divergence between the two isozymes; unlike *Phlpp1*-deficient mice, *Phlpp2*-null mice exhibit normal limb length and comparatively modest alterations in chondrocyte biology (15,16). Despite these isozyme-specific differences, the precise role of PHLPP2 in osteoclast differentiation and resorptive activity, as well as its overall impact on bone remodeling, remains unknown.

Circulating sex hormones are well-established regulators of skeletal homeostasis in both males and females, with estradiol (E2) playing a central role in limiting osteoclast-mediated bone resorption (17). Although estrogens are essential for maintaining bone mass in both sexes, and declining levels drive bone loss in humans and preclinical models, females exhibit higher circulating E2, increased estrogen receptor (ERα/β) density, and greater responsiveness to E2 signaling than males (18–20). Local estradiol synthesis by bone cells via aromatase may further contribute to site-specific regulation of remodeling (21,22). Despite these insights, the intracellular signaling mechanisms within osteoclasts that govern sex- and site-specific bone remodeling remain incompletely understood (23).

The goal of this study is to define the role of *Phlpp2* in osteoclast differentiation, resorptive function, as well as sex- and site-specific bone remodeling. To this end, we generated a myeloid-targeted *Phlpp2* conditional knockout mouse line (*Phlpp2* cKO, via LysM-Cre) to evaluate appendicular and axial microarchitecture, bone histomorphometry, *in vitro* osteoclastogenesis and resorption, as well as transcriptomic and paracrine regulation of pre-osteoblasts. We demonstrate that myeloid-directed ablation of *Phlpp2* increases cortical bone in the femur and tibia but increases trabecular bone in the L5 vertebra exclusively in female mice. Additionally, we show that *Phlpp2* cKO promotes osteoclast formation, impairs resorption, and elevates *Ccl7* expression to stimulate pre-osteoblast migration.

## 2. Materials and Methods

### 2.1. Generation of Phlpp2 Conditional Knockout Mice

To generate experimental mice, C57BL/6J mice harboring floxed *Phlpp2* (*Phlpp2*^fl/fl^) were crossed with mice expressing Cre-recombinase under the control of the *Lyz2* promoter. This crossing produced Phlpp2^fl/fl^ harboring a Cre allele, referred to as *Phlpp2* cKO_LysM_. Mice were genotyped for the presence of Cre as previously described (11). For the *Phlpp2* allele, forward (5’-GATGCTCTGCTTCTGCTCCTGTGC-3’) and reverse (5’-GATATGAGGAACGAAGCAATATGGG-3’) DNA primers were used. Cre genotyping primers were for the forward (5’-TCCAATTTACTGACCGTACACCAA-3’) and for the reverse (5’-CCTGATCCTGGCAATTTCGGCTA-3’). Cre-harboring mice with floxed *Phlpp2* alleles were denoted as *Phlpp2* conditional knockouts (*Phlpp2* cKO_LysM_, cKO). Cre-negative littermates were used as controls where appropriate. Mice were housed in an accredited facility under a 12-hour light/dark cycle with water and food provided *ad libitum*. All animal research was conducted according to the guidelines provided by the National Institute of Health, the Institute of Laboratory Animal Resources, and the National Research Council. The University of Minnesota Institutional Animal Care and Use Committee approved all animal studies (protocol #2502-42747A). Mice were euthanized via CO2 asphyxiation followed by cervical dislocation as a secondary measure. Power analysis estimated a need for 7-9 mice in each group to detect changes in each group to provide 80% power to detect a 50% change in BV/TV (α = 0.05).

### 2.2. Micro-computed Tomography

The femurs of 12-week-old male and female *Phlpp2* cKO_LysM_ (n=7) mice and sex-matched, Cre-negative control littermates (n=10) were harvested and fixed in 10% neutral buffered formalin (NBF) for 24 hours then stored in 70% ethanol. An XT H 225 micro-computed tomography (μCT) machine (Nikon Metrology Inc., Brighton, MI, USA) set to 120kV, 61 μA, 720 projections at two frames per projection with an integration time of 708ms as previously described was used to scan harvested femurs (11). The scanning parameters were set at an isometric voxel size of 7.11μm with a 1mm aluminum filter. The duration of each scan was 17 minutes. The scanning volumes were reconstructed using Ct Pro 3D (Nikon Metrology Inc.) before converting them to a readable format using VGStudio Max 3.2 (Volume Graphics GmbH, Heidelberg, Germany) for subsequent analysis. For consistency of analysis, DataViewer (SkyScan, Bruker microCT, Kontich, Belgium) was used to reorient our reconstructions, creating a new bitmap dataset. From this dataset, morphometric analysis was performed using SkyScan CT-Analyzer (CTAn, Bruker microCT, Belgium). Bone length was determined via calculation of length from CTAn when sample scans were loaded. We followed Bruker’s guidelines for analysis within the musculoskeletal field by the ASBMR standard (24,25). Two distinct regions of interest (ROIs) for 3D analysis of trabecular and cortical bone were set. Trabecular ROI was set in the distal metaphysis 0.7mm proximal to the growth plate, extending 1.5mm proximally toward the bone diaphysis. For cortical bone, the set ROI is a 0.5mm section of the mid-diaphysis defined as 4mm from the growth plate. Automated contouring was used to set our ROIs, editing manually when necessary. Binary selection was used to delineate between bone and surrounding tissues/background in the ROIs, resulting in a global threshold of 114 for our samples. For our trabecular ROI, bone volume per total volume (BV/TV), trabecular thickness (Tb.Th), trabecular spacing (Tb.Sp), trabecular number (Tb.N) and connectivity density (Conn.Dn) was measured. Cortical area per tissue area (Ct.Ar/Tt.Ar) and cortical thickness (Ct.Th) was measured for the cortical ROI. For qualitative assessment of bone phenotype, 3D models of the ROIs were generated via CTVox (Bruker microCT, Belgium). Additionally, the images generated from our ROI were used to measure bone mineral density (BMD) of the femoral cortex, relative to phantoms of known density (0.3 and 1.25g/cm^3^ CaHA). We also isolated the L5 vertebral body in our mice to assess cortical, trabecular, and BMD parameters using the same methodology and a global threshold of 102.

### 2.3. Static and Dynamic Histomorphometry

For static histomorphometry, the right tibiae from 12-week-old female *Phlpp2* cKO_LysM_ mice (n=4-6) and sex-matched control littermates (n=4-9) were isolated and fixed in 10% neutral buffered formalin (NBF) for 24 hours. Samples were then decalcified in 15% EDTA for two weeks before storing them in 70% ethanol. Tibiae were paraffin embedded and 7-micron thick sections were generated for TRAP/Fast Green (Sigma, #387A-1KT) and Masson’s Trichrome staining and standardized histomorphometry was performed as previously described (26,27). Dynamic histomorphometry was performed in the right femurs of the mice after μ-CT analysis was completed. Mice were injected with calcein at a dosage of 10mg/kg at 14 days, 3 days, and 1 day prior to euthanasia. Femurs were cryopreserved via immersion in a 15% solution of sucrose in PBS for at least 6 hours before switching to a 30% sucrose solution for at least 24 hours. Femurs were embedded in Optimal Cutting Temperature compound (OCT) and 10-micron thick sections were generated. Sections were baked at 60C for at least one hour and quenched with Vector TrueVIEW Autofluorescence Quenching Kit with DAPI (Vector Laboratories, SP-8500-15) to reduce bone autofluorescence. Calcein-labeled bone was imaged under FITC fluorescence at an emission wavelength of 514nm. Calcein labels were used to measure mineral apposition rate (MAR) in the trabeculae and cortex

### 2.4. Osteoclastogenesis and Bone Resorption Assays

Bone marrow macrophages (BMMs) were harvested from 6-8-week-old female *Phlpp2* cKO_LysM_ mice and their sex-matched littermate controls as described previously (27). Cells were cultured in phenol-free alpha-MEM overnight in the presence of 50ng/mL rM-CSF (#410-ML, R&D Systems, Minneapolis, MN, USA). Non-adherent cells were collected and cultured with M-CSF and 100ng/mL rRANKL (#315-11, PreproTech, Rocky Hill, NJ, USA) in a 96-well plate at a seeding density of 0.27 x10^6^ cells per well. On day 4 of culture, cells were fixed in 10% NBF or lysed on ice in buffered SDS (0.1% glycerol, 0.01% SDS, 0.1 m Tris, pH 6.8) or TRIZOL for further analysis. To quantify osteoclast number and area, the fixed cells were TRAP stained (#387A-1KT, Sigma-Aldrich, St. Louis, MO, USA), then the entirety of the well-space was imaged to account for all osteoclasts. We defined an osteoclast as any TRAP-positive cell containing 3 or more nuclei, as described previously (27). Conditioned media (CM) from these cultures was harvested for use in other experiments. These experiments were repeated thrice with independent biological replicates.

BMMs were also seeded onto bovine bone discs and cultured for 10 days in osteoclastic conditions, refeeding every 3-4 days. On day 10 of culture, we lysed the cells in 5% bleach solution and stained the bone slices with toluidine blue, performed in triplicate for each group as previously described (27).

#### 2.5.1 Bulk RNA-Sequencing

Total RNA was harvested from cultured osteoclasts in our biological triplicates using TRIZOL (Invitrogen, Carlsbad, CA, USA) and chloroform, reverse transcribing 1μg using the SuperScript III first-strand synthesis system (Invitrogen). RNA samples were submitted to the University of Minnesota Genomics Center for high-throughput sequencing.

#### 2.5.2 Bulk RNA-Analysis

Quality control, data alignment, and gene quantification was analyzed using the CHURP pipeline (Baller et al., 2019) at the University of Minnesota Supercomputing Institute (MSI). 2 x 150bp FastQ paired end reads for 12 samples (n=50.9 million average per sample) were trimmed using Trimmomatic (v 0.33) enabled with the optional “headcrop -3” option, “-q” option; 3bp sliding-window trimming from 3’ end requiring minimum Q30. Quality control on raw sequence data for each sample was performed with FastQC. Read mapping was performed via Hisat2 (v2.1.0) using the mouse genome (GRCm39) as a reference. Gene quantification was done via FeatureCounts for raw read counts. Differentially expressed genes were identified using edgeR (QLF) after correcting for batch effect via ComBat-seq. We filtered the generated list based on a minimum Log2 FC > 1 and FDR-corrected p < 0.05 (28,29).

### 2.6. RNA Extraction and Semi-quantitative PCR

Total RNA was harvested from cultured osteoclasts as described above. The resulting cDNA was used to assess gene expression via real-time PCR using primers listed in Table 1. Fold change in gene expression was calculated for each sample using the 2^ΔΔCq^ method relative to control after normalization of gene-specific Cq values to Ywhaz Cq values, as done previously (27). Shown are data from three females per group of each genotype with three independent replicate experiments.

**Table 1:**
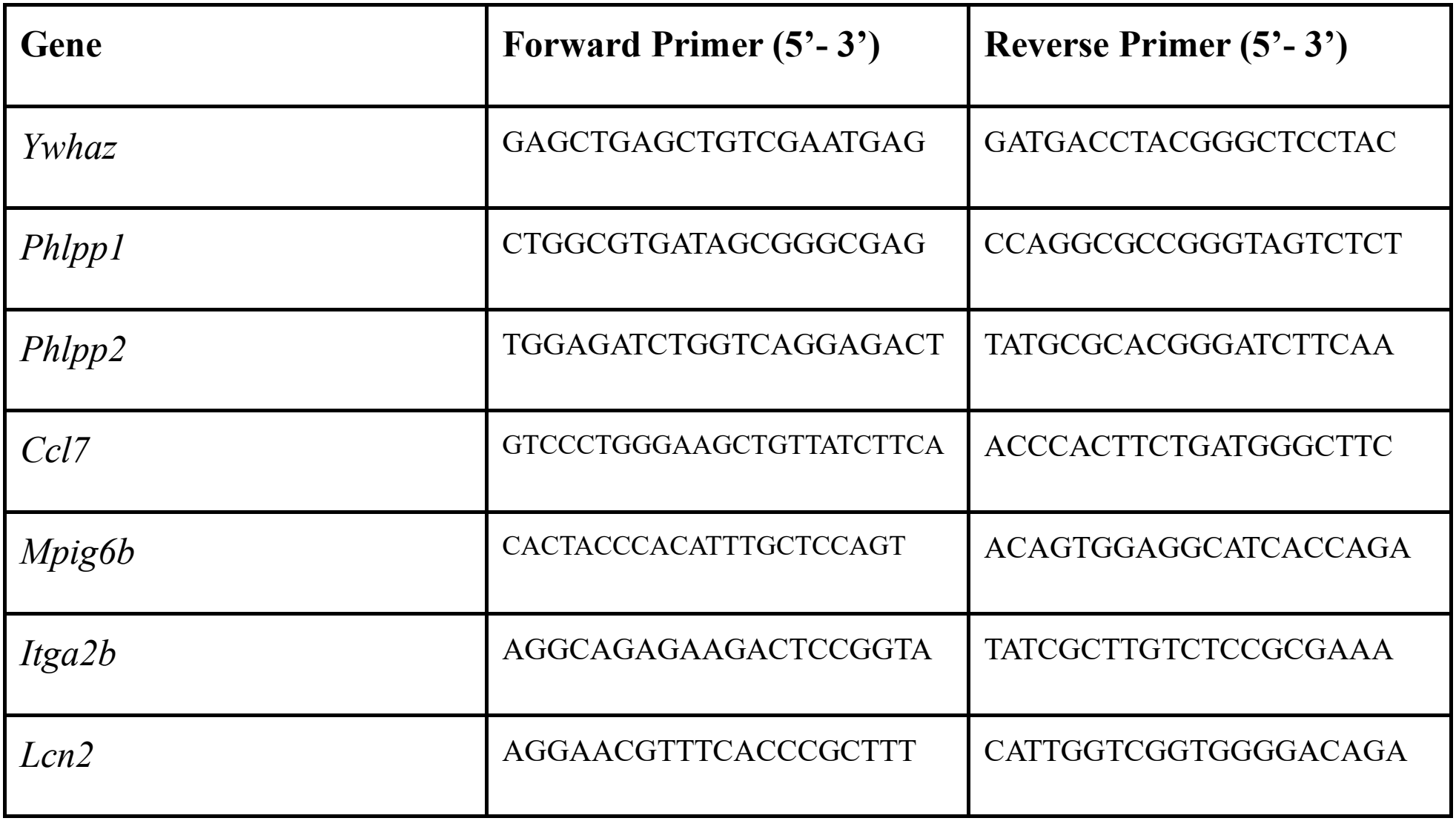
List of primers utilized for quantitative PCR.

### 2.7. Western Blotting

Cell lysates were collected from our osteoclast cultures in a buffered SDS solution (0.1% glycerol, 0.01% SDS, 0.1 m Tris, pH 6.8) on ice. Total protein concentrations were obtained via Bio-Rad DC assay (Bio-Rad, Hercules, CA, USA). Protein (20μg) was resolved by SDS-PAGE and transferred to a polyvinylidene difluoride membrane. Western blotting was performed with antibodies listed in Table 2 (1:500 dilution and corresponding secondary antibodies conjugated to HRP (Cell Signaling Technology)). Antibody binding was detected via Supersignal West Femto Chemiluminescent Substrate (Pierce Biotechnology, Rockford, IL, USA).

**Table 2:** List of antibodies used for Western blotting of osteoclast culture protein lysates.

| **Antibody** | **Source** | **Dilution** |
|---|---|---|
| H3 | Abcam (ab1791) | 1:10,000 |
| PHLPP2 | Thermofisher Scientific (PA5-31319) | 1:500 |
| phospho-AKT (Ser473) | Cell Signaling Technology (4060) | 1:1,000 |
| Pan-AKT | Cell Signaling Technology (4685) | 1:1,000 |
| phospho-p44/42 MAPK (ERK1/2) (Thr202/Tyr204) | Cell Signaling Technology (9101) | 1:1,000 |
| p44/42 MAPK (ERK1/2) | Cell Signaling Technology (4695) | 1:1,000 |
| Anti-Rabbit IgG HRP-Linked | Cell Signaling Technology (7074S) | 1:10,000 |
| Anti-Mouse IgG HRP-Linked | Cell Signaling Technology (7076) | 1:1,000 |

### 2.8. CCK-8 Assays

MC3T3-E1 pre-osteoblasts were seeded in a 96-well plate at a density of 10,000 cells per well with 200μL incubation medium (αMEM without ascorbic acid, 10% FBS) in a 1:1 mix with CM derived from either female control or *Phlpp2* cKO osteoclasts. Cells were left to proliferate for a period of 24 hours before the addition of 10μL of CCK-8 solution. Upon addition of CCK-8, cells were incubated for 4 hours. At hours 1 and 4 of incubation, absorbance levels of the cells were measured at 450nm using an AccuSkan™ FC Filter-Based Microplate Photometer (Fisher Scientific, catalog number: 14-377-575).

### 2.9. Scratch Assays

MC3T3-E1 pre-osteoblasts were seeded at a density of 60,000 cells/well in a 24-well plate. When they reached confluence, the culture medium was replaced with a 1:1 mix of incubation medium and CM collected from female control and cKO osteoclast cultures (n=3/group) as described above. A scratch was made down the center of each well using a 20μL micropipette tip. Images of the upper, lower, and middle bounds of the scratches were taken 0, 6, 8, 10, 18, and 24 hours after the initial scratch was made. The area of space lacking cells was measured for each image.

### 2.10. Osteogenesis Assays

In a 48-well plate, confluent MC3T3-E1 pre-osteoblasts were cultured in osteogenic media (αMEM, 20% FBS, 50 μg/mL ascorbate, 10 mM β-glycerol phosphate, 1 × 10^-7^ M dexamethasone) in a 1:1 ratio with CM from either female control or cKO osteoclast cultures (n=3/group). Cultures were refed every 2-3 days. Cells were fixed then stained with Alizarin red on day 14 of culture. Stained wells were imaged and absorbances were measured at 405nm.

### 2.11. Data Analysis

Statistics were performed in GraphPad Prism (Version 11) using Student’s *t*-test or one-way ANOVA as appropriate and post hoc tests for multiple comparisons when necessary. Specific *p* values are shown within figures, with *p* < 0.05 considered as significant. Most data are shown as box plots from the 25th to 75th percentiles, with whiskers extending to the minimum and maximum value and means shown by horizontal lines or means ± standard error of the mean. Data is publicly available at [gene expression omnibus].

## 3. Results

### 3.1. Deletion of Phlpp2 in LysM-Expressing Cells Enhances Cortical Bone in Female Mice

Our prior work demonstrated that deletion of *Phlpp1* in LysM-Cre-expressing cells enhanced trabecular bone mass in female mice. To determine how *Phlpp2* may differentially impact bone mass, we crossed *Phlpp2* floxed mice with Lyz2 promoter-driven Cre-expressing mice (LysM-Cre). We first confirmed successful deletion of *Phlpp2* within ex vivo generated osteoclasts via qPCR (Fig.1A). Micro-CT scanning revealed a 4.13% increase in midshaft femoral Ct.Ar/Tt.Ar when comparing *Phlpp2* cKO_LysM_ females to control females (42.9% ± 0.72 vs 41.2% ± 0.44, *p*=0.006, Fig.1B,C) as well as a 6.37% increase in Ct.Th (0.178mm ± 0.003 vs 0.169mm ± 0.0007, *p*=0.005, Fig.1B,D). No changes to cortical bone were observed within males (Fig 1B-D).

**Figure 1:**
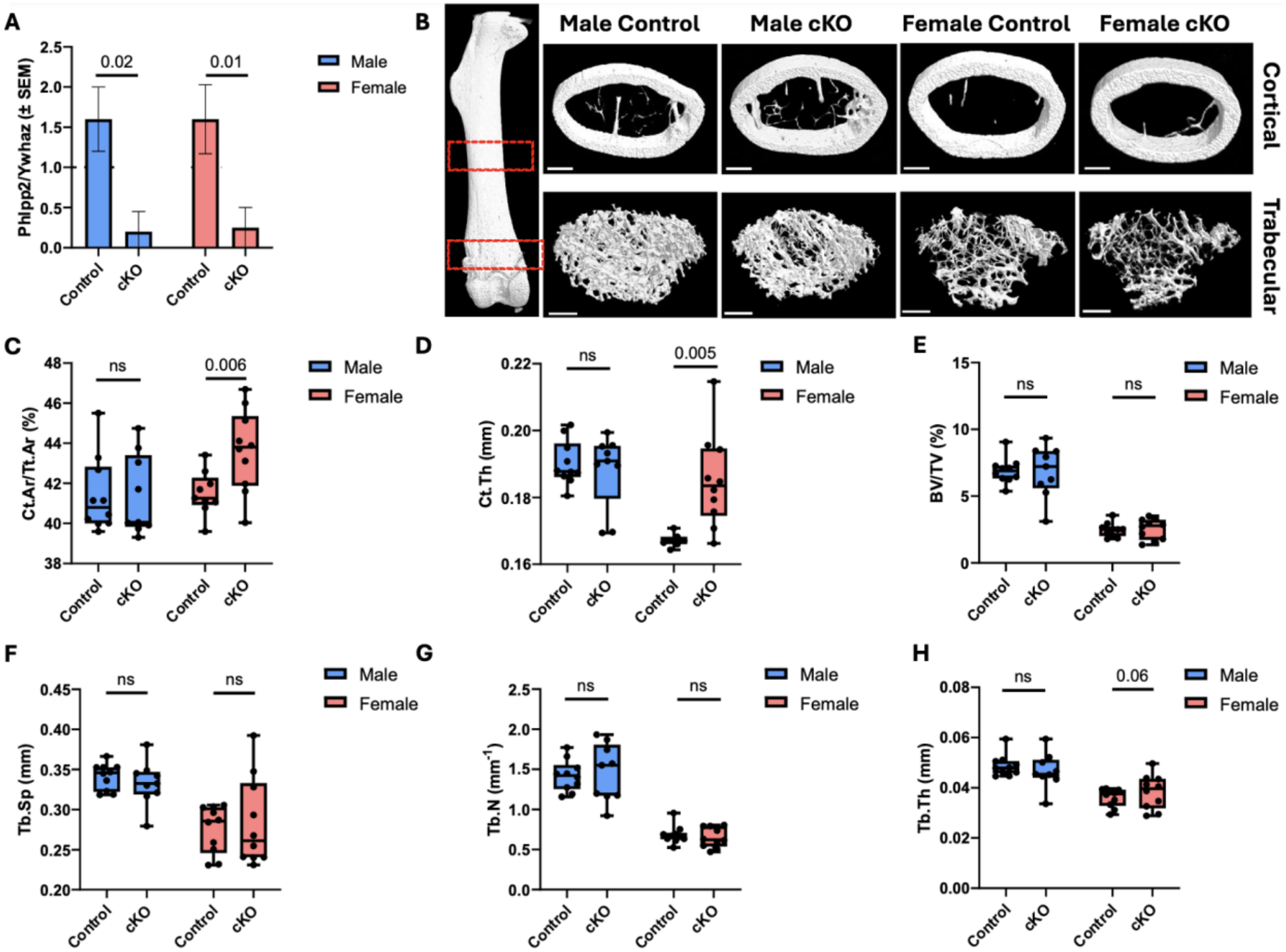
Ablation of Phlpp2 via LysM-Cre enhances cortical bone in female mice. A) qPCR of osteoclasts derived from bone marrow macrophages (BMMs) of our mice confirm significant reduction of Phlpp2 expression in our deletion model. B) Representative reconstructions of our cortical and trabecular ROIs in our experimental and control groups at 12 weeks of age (n=7-10). C-H) Micro-CT analysis of C) cortical bone area per total area, D) cortical thickness, E) trabecular bone volume per total volume, F) trabecular separation, G) trabecular number, and H) trabecular thickness in our male and female 12-week-old mice and age-matched control littermates. Sexes were compared separately. P-values calculated from Student’s T-test are displayed.

We then assessed distal femoral trabecular bone mass and microarchitecture. Trabecular bone mass, number, and separation were unaltered by *Phlpp2* deletion (Fig.1E-G). In contrast, *Phlpp2* ablation showed a trend toward increased distal femoral trabecular thickness (0.123mm ± 0.003 vs 0.116mm ± 0.003, *p*=0.06, Fig.1H). No changes to distal femoral bone mass or microarchitecture were noted amongst males (Fig 1B, E-H). We saw no significant differences in femur length as well as cortical Ec.Pm, Ps.Pm, Cl.Ct.Po, Conn.Dn, or cortical BMD in our femoral ROIs (Fig.S1A-F).

We next assessed bone mass and microarchitecture with the L5 vertebral body. Micro-CT analyses reported no significant difference in vertebral Ct.Ar/Tt.Ar or Ct.Th (Fig. S2A-D). Vertebral body BV/TV and Tb.Th were increased by *Phlpp2* deletion (7.3% ± 0.59 vs 5.9% ± 0.35, *p*=0.04, 0.045mm ± 0.0006 vs 0.042mm ± 9E-4, *p*=0.03, respectively, Fig.S2A-B, E-F). Differences in Tb.N, Tb.Sp, and Conn.Dn were not significant. We also noted enhanced BMD within the cortex of *Phlpp2* cKO L5 vertebral bodies in females (0.84g/cm^3^ ± 0.012 vs 0.74g/cm^3^ ± 0.017, *p*=0.001, Fig.S2J). In summary, *Phlpp2* ablation enhances cortical bone in the long bones and enhances trabecular bone in the lumbar vertebral bodies of female mice.

### 3.2. Phlpp2 Ablation Increases Bone Surface Osteoclasts and Mineral Apposition Rate

To assess potential cellular mechanisms promoting altered femoral bone mass of *Phlpp2*-ablated mice, we next performed static bone histomorphometry. We confirmed increased Ct.Th within the tibiae of 12-week-old female *Phlpp2* cKO mice (72.96μm ± 4.86 vs 37.26μm ± 3.86, *p*<0.001, Fig.2A,B). This was accompanied by an increase in the N.Oc/BS (6/mm ± 0.6 vs 4/mm ± 0.5, *p*=0.03, Fig.2A,C). We noted no significant differences in the number of osteoclasts on the endosteal or periosteal surfaces of tissue sections (Fig.2A,D, E).

**Figure 2:**
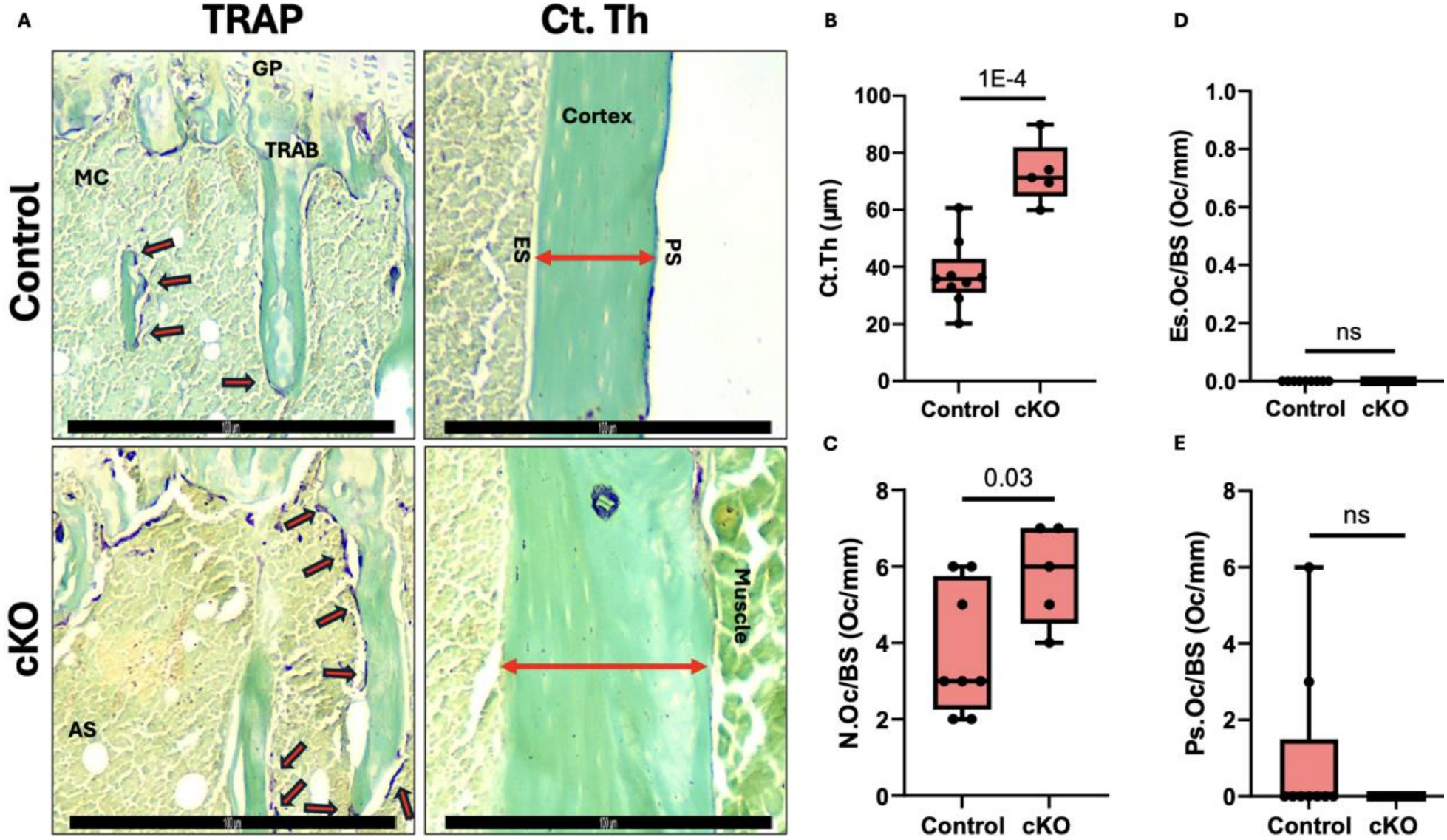
LysM-Cre directed ablation of Phlpp2 increases bone surface osteoclasts. A) Paraffin sections of the tibia of Phlpp2-deficient 12-week-old female mice (n=5) and sex-matched control littermates (n=8-9) were obtained and TRAP/Fast Green stained to visualize bone surface osteoclasts. Cortical thickness was also secondarily assessed via TRAP/Fast Green stain. B) Thickness of cortex of tibial paraffin sections. C) Number of bone-surface osteoclasts per bone surface. D-E) Number of surface osteoclasts on the endosteal (Es.Oc) and Periosteal (Ps.Oc) per bone surface (BS). Significant P-values calculated from Student’s T-test are displayed. GP=growth plate, MC=medullary cavity, TRAB=trabeculae, AS=Adipose, ES=endosteal surface, PS=periosteal surface.

Masson’s Trichrome staining of tibial bone revealed no significant difference in bone-surface osteoblast populations between *Phlpp2* cKO mice and control littermates (Fig. 3A, B). Dynamic histomorphometry identified a non-significant trend towards increased trabecular MAR (2.17μm/day ± 0.27 vs 1.71μm/day ± 0.06, *p*=0.1, Fig. 3A, C). Within the cortex, MAR was significantly enhanced with female *Phlpp2* cKO mice (1.685μm/day ± 0.261 vs. 0.797μm/day ± 0.138, *p*=0.03, Fig. 3A, D). These data highlight a general increase in osteoclast numbers and bone mineralization in the long bones of *Phlpp2* deficient female mice.

**Figure 3:**
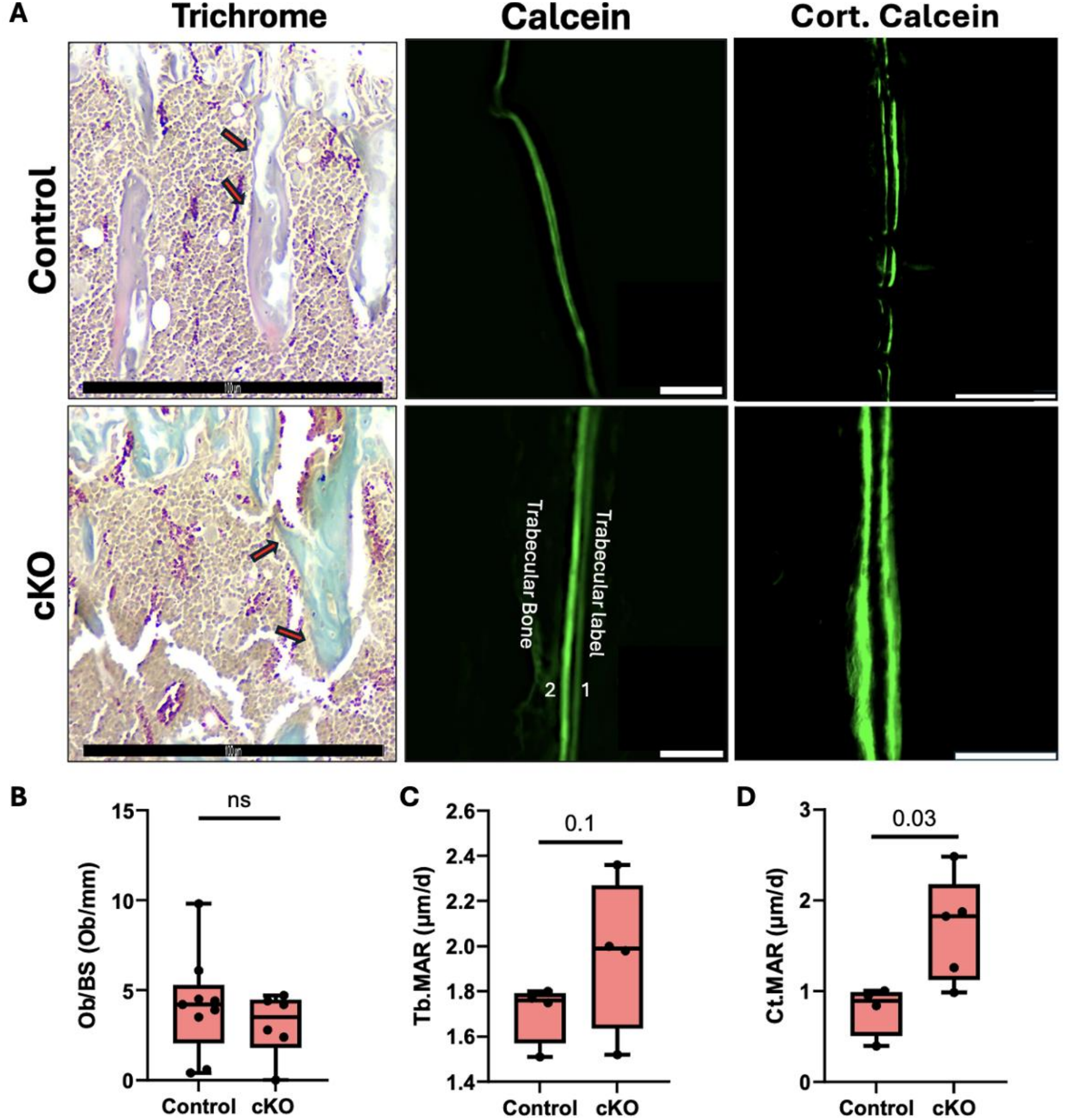
Phlpp2 ablation does not impact osteoblast numbers but enhances bone mineralization. A) Paraffin sections of the tibia of *Phlpp2* deficient 12-week-old female mice (n=4-6) and sex-matched control littermates (n=4-9) were obtained and Masson’s Trichrome stained to visualize bone surface osteoblasts. Additionally, mice were injected with 10mg/kg calcein 14, 3, and 1 days prior to end point to visualize and quantify mineral apposition rate (MAR) calculated from the area encompassed by our calcein labels. B) Number of bone-surface osteoblasts. C-D) MAR of the C) Trabeculae and D) Cortex. Significant P-values calculated from Student’s T-test are displayed.

### 3.3. Phlpp2 Ablation Enhances Osteoclastogenesis but Reduces Resorptive Activity

To assess cell autonomous effects of *Phlpp2* deletion, we cultured BMMs from the hind limb long bones of 6-8-week-old female *Phlpp2* cKO mice and their control littermates in osteoclastogenic conditions. *Phlpp2* ablation increased osteoclast numbers compared to control cultures by 135% (468 cells per well ± 8 vs. 199 cells per well ± 22, *p*<0.001, Fig. 4A-C) accompanied by a 1.5-fold increase in average osteoclast size (308.4μm^2^ ± 11.6 vs. 197.2μm^2^ ± 6.6, *p*=0.007 Fig. 4A, B, D).

**Figure 4:**
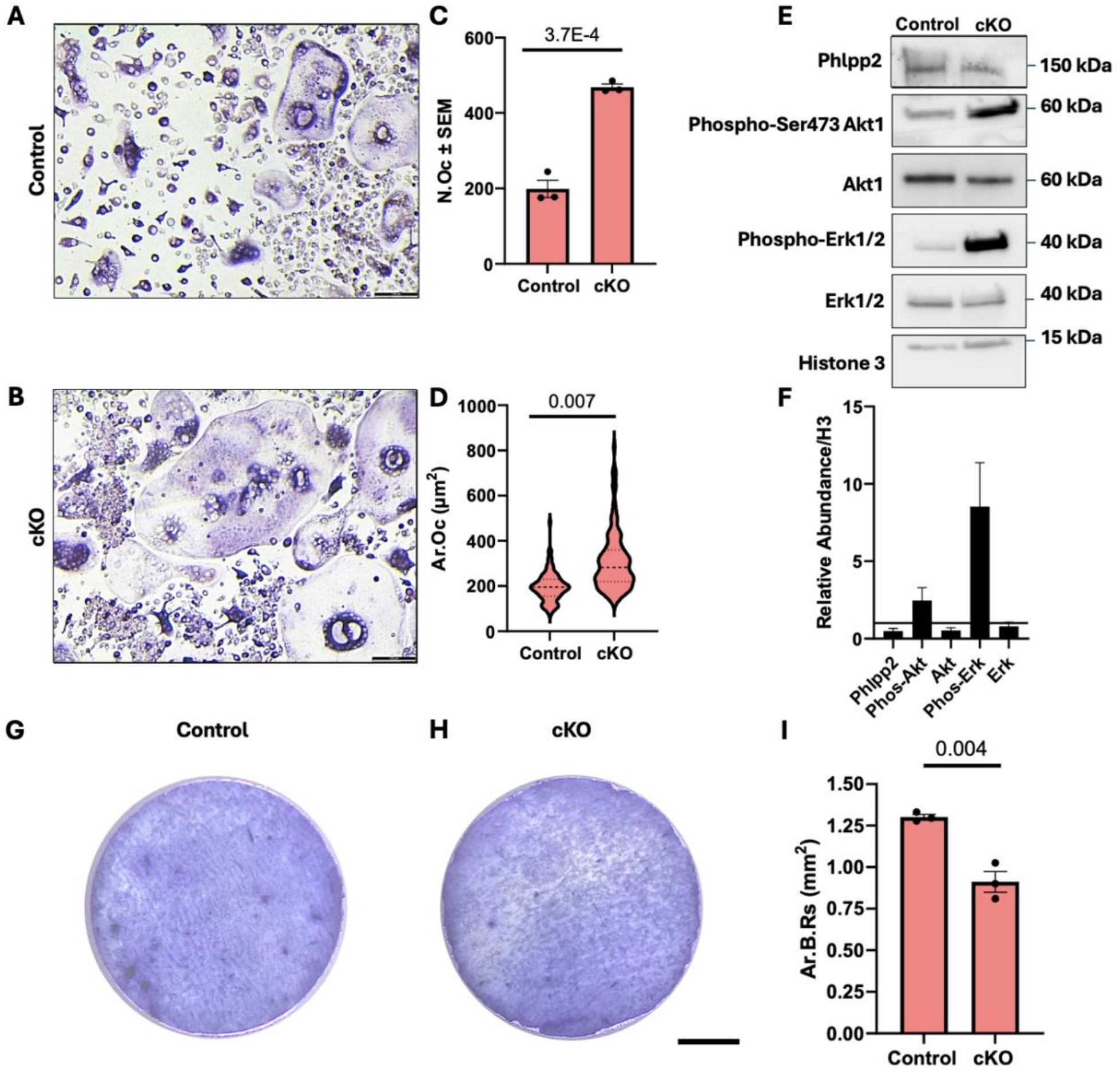
LysM-Cre directed ablation of *Phlpp2* in female mice enhances osteoclastogenesis but impairs resorption. We harvested bone marrow macrophages (BMMs) from 6-8-week-old female Phlpp2 cKO mice and control littermates. A-B) BMMs were cultured under osteoclastic conditions for four days and then fixed in 10% neutral-buffered formalin and TRAP stained. C-D) Whole well counts of osteoclast population and area were obtained. We defined osteoclasts as any TRAP-positive cell containing 3 or more nuclei. *p* values are as shown. E-F) Western and quantification of protein levels. G-H) Bone slice resorption assays and I) quantification of the area of resorbed. *p* values are as shown.

Western blotting confirmed diminished PHLPP2 levels by *Phlpp2* cKO osteoclasts as well as corresponding increases in AKT1 and ERK1/2 phosphorylation (Fig. 4E, F). Bone slice resorption assays revealed a 30% decrease in the area of resorbed bone by *Phlpp2* cKO cultures (0.912mm^2^ ± 0.06 vs. 1.302mm^2^ ± 0.02, *p*=0.004, Fig. 4G-I). These results suggest that *Phlpp2* ablation enhances osteoclastogenesis but suppresses resorption.

### 3.4. Phlpp2 Ablation Enhances Expression of Ccl7 and Enhances Migration of MC3T3-E1 Pre-osteoblasts

In order to identify potential molecular mechanisms governing altered osteoclastogenesis and bone remodeling observed with *Phlpp2* ablation, we performed unbiased bulk RNA-Seq using female in vitro cultured osteoclasts. Figure 5A depicts differentially expressed genes within a volcano plot. Genes demonstrating a log 1.2-log fold change or greater included *Ccl7*, *Mpig6b*, *Itga2b*, and *Lcn2* amongst others (Fig.5B). Importantly, *Phlpp2* levels were reduced when comparing cKO osteoclasts to controls. We confirmed upregulated *Ccl7* expression by *Phlpp2* cKO osteoclasts (2.2 ± 0.23-fold, *p*=0.05, Fig.5C), but were unable to confirm altered expression of *Mpig6b*, *Itga2b*, and *Lcn2* within independent triplicate osteoclast cultures.

**Figure 5:**
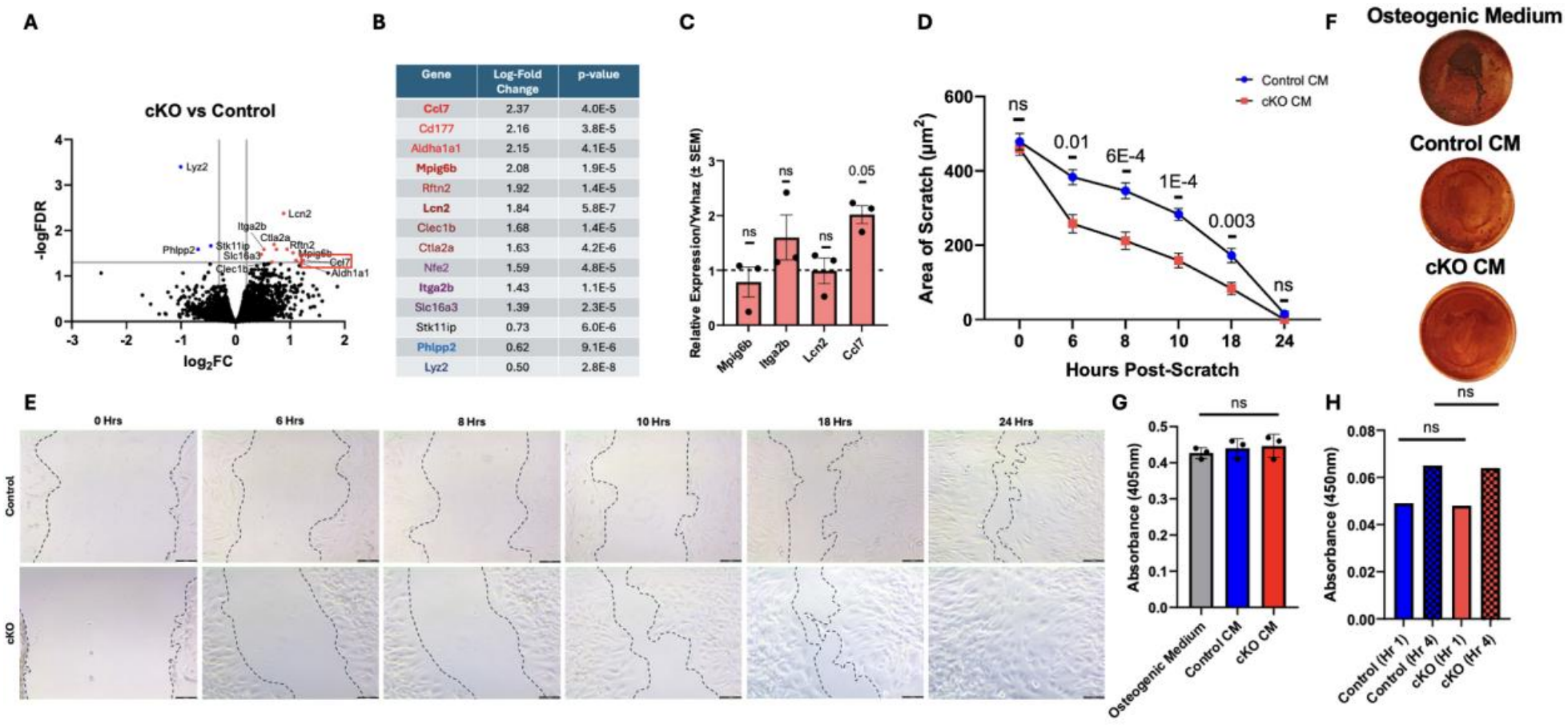
*Phlpp2* ablation enhances expression of *Ccl7* in osteoclasts and chemotaxis of osteoblast precursors. A) RNA was harvested from our cKO and control osteoclast lysate derived from 6-8-week-old female mice. We performed unbiased bulk RNAseq to identify differentially expressed genes. Shown is a volcano plot of the resulting data. B) List of differentially regulated genes demonstrating a >1.2 log fold-change. C) qPCR differentially expressed genes within independent osteoclast cultures. *p* values are as shown. D-H) In vitro coupling assays using conditioned media (CM) collected from control or *Phlpp2* cKO osteoclast were performed. D, E) Scratch assays were performed and the D) scratch area was measured for each time point at three locations. E) Representative images with area of scratch are displayed with a dotted border around the scratch. *p* values are as shown. F) Representative images of Alizarin Red stains of MC3T3-E1 cultures grown in osteogenic conditions with no CM or CM from control/cKO osteoclast cultures. G) We then quantified the absorbance of the stain. H) We performed a CCK-8 assay to assess proliferation of MC3T3-E1 pre-osteoblasts with the use of control or cKO CM after 24 hours of incubation.

*Ccl7* (C-C motif chemokine ligand 7, MCP-3) is a secretory chemokine known to aid pre-osteoblast recruitment and differentiation (30). Increased bone parameters and MAR coupled with enhanced osteoclastogenesis and *Ccl7* expression in vitro, suggested altered bone coupling. Therefore, we next determined if increased *Ccl7* expression impacted pre-osteoblast recruitment, migration, and/or maturation/activity. We first performed in vitro scratch assays using MC3T3-E1 pre-osteoblasts cultured in a 1:1 ratio of alpha MEM:osteoclast CM. A significant acceleration in scratch closure was observed at all points except for the 0- and 24-hour mark when comparing cells cultured in *Phlpp2* osteoclast CM to control CM (Fig. 5D, E). On average, the area of the scratch cultured with cKO CM was 58% ± 4% that of the control CM group (*p*=0.001) at each intermediate time point (Fig, 5D, E). The rate of closure was significantly higher within the first six hours post-scratch in the cKO group compared to the control group (42.6% ± 5.5% vs. 17% ± 7.7%, *p*=0.05) (Fig.5D). We next cultured pre-osteoblasts under osteogenic conditions to assess mineralization but found no significant differences between groups (Fig.5F, G). Finally, we determined if soluble factors produced by *Phlpp2* ablated osteoclasts impacted MC3T3-E1 proliferation via CCK-8 assays but noted no measurable differences (Fig.5H). Taken together, these data suggest that *Phlpp2* suppresses the taxis of pre-osteoblasts potentially via dampened expression of *Ccl7* in osteoclasts.

## 4. Discussion

In this study, we show that LysM-Cre-driven deletion of *Phlpp2* in myeloid lineage cells enhances cortical bone in the femur and tibia and trabecular bone in the L5 vertebra exclusively in female mice. Additionally, ablation of *Phlpp2* in female osteoclasts enhances their size and number while also impairing their ability to resorb bone. Female-derived *Phlpp2*-deficient osteoclasts exhibit increased expression of *Ccl7* and culturing MC3T3-E1 pre-osteoblasts with conditioned media from these cells enhances their migration during a scratch assay.

Prior research on the role of *Phlpp2* in the skeleton is sparse. Weaver et al. demonstrated that *Phlpp2* ablation does not impact endochondral ossification. In fact, *Phlpp2* germline deletion produced mice indistinguishable from their wildtype counterparts (16), though the data were trending and may be underpowered. Instead, most studies of PHLPP2 have focused on its tumor-suppressive function in malignancies such as multiple myeloma, where reduced PHLPP2 expression is associated with disease progression (14). As of now, current knowledge on *Phlpp2* fails to describe its major contribution to bone remodeling.

Our results suggest that *Phlpp2* suppresses bone mass via osteoclast differentiation and activity and that this suppression is both sex-specific and site-specific. *Phlpp2* suppresses cortical bone within the appendicular skeleton but trabecular bone within the lumbar vertebrae. We also observed reduced osteoclast resorption in cKO osteoclasts derived from femoral BMMs; this loss in activity may explain the increase in Ct.Ar/Tt.Ar and Ct.Th. Evidence of site-specific modeling exists in pre-clinical and clinical studies. For example, bone remodeling rates differ by skeletal site, with the lumbar spine often showing greater metabolic activity than proximal femoral sites (23,31–32). Likewise, the higher turnover rate within the vertebrae imparts greater sensitivity to systemic changes and age-related decline (33–35). These differences have important clinical consequences. In humans, bone mineral density reductions within the vertebrae begin earlier and accelerate after the menopause, whereas appendicular sites demonstrate little decrease in BMD pre-menopause but become increasingly susceptible to age-related decline later in life (35–38). Compartment- and site-specific differences have similarly been observed following deletion of the related *Phlpp1*. Myeloid progenitor directed deletion of *Phlpp1* resulted in enhanced trabecular BV/TV and Tb.Th in the long bones of female mice, but not cortical bone (27). In contrast, *Phlpp1* ablation resulted in no changes to vertebral body trabecular bone (27). These differences highlight the functional divergence between *Phlpp1/2* in regulating bone remodeling across skeletal sites and compartments.

Beyond this, *Phlpp2* deletion elevated *Ccl7* expression by osteoclasts. Moreover, *Phlpp2* cKO osteoclast CM increased the migration of pre-osteoblast MC3T3-E1 cells. *Ccl7* is primarily secreted by monocyte/macrophage lineage cells and functions as a chemotactic signal during bone remodeling (39). A relevant role of *Ccl7* is seen in its ability to recruit both osteoclast and osteoblast precursors to sites of remodeling (30,39). Following from this point, the enhanced expression of *Ccl7* in *Phlpp2-*deficient osteoclasts may drive the local recruitment of osteoblast precursors. Coupled with reduced resorptive activity of more abundant cKO osteoclasts, increased precursor recruitment could drive overall bone formation through sheer osteoblast numbers, rather than altering cell-intrinsic osteoblast maturation or activity, which did not differ between control and cKO treatments. *Ccl7* has previously been shown to be pro-osteoblastogenic and variably pro-osteoclastogenic, directly influencing both lineages (30, 39). Future study will be required to definitively link osteoclast-osteoblast coupling with *Ccl7* as a key part of a mechanism to promote enhanced bone mass by way of increased mineral apposition.

While this proposed coupling mechanism helps explain how *Phlpp2* ablation in osteoclasts increases overall bone mass, it does not explain why this enhancement is compartment- and site-specific. Cortical and trabecular bone are subject to distinct mechanical loading environments (40), and these biomechanical differences are accompanied by compartment-specific variations in cellular recruitment and intracellular signaling. For instance, activity of the Wnt/β-catenin pathway exerts a stronger effect on trabecular osteoclasts (41). Estrogen receptors alpha (Erα, Esr1) and beta (Erβ, Esr2) differentially regulate pre-osteoblasts and pre-osteoclasts across trabecular and cortical bone, with distinct effects observed at periosteal and endosteal surfaces (42–44). Together, these compartment-specific differences in mechanical loading, cellular recruitment, and hormonal signaling likely establish distinct regulatory thresholds that determine whether *Phlpp2* ablation predominantly alters cortical or trabecular bone.

Because the skeletal phenotype of *Phlpp2* cKO mice is restricted to females, estrogen signaling is a compelling candidate mechanism governing how PHLPP2 regulates osteoclastogenesis and bone mass. Estrogens limit osteoclast survival and resorptive activity (17, 45). Although direct interactions between PHLPP2 and estrogen signaling have yet to be explored, our prior work demonstrated that *Phlpp1* is regulated by estrogen in osteoclasts and that its deletion yields a similarly female-specific bone phenotype (27). While many studies on *Phlpp1/2* do not note sex-based differences, our work suggests that Phlpp1/2 may control dimorphic bone remodeling. Future studies that examine the intersection of estrogen and PHLPP1/2 signaling are therefore warranted.

There are several other limitations to our study. While our data establish a cellular and transcription framework for the functions of *Phlpp2* within the skeleton, the precise downstream mechanisms through which Phlpp2 facilitates bone resorption and limits cortical bone and osteoclastogenesis remain to be fully defined. Additionally, further analysis of our bulk RNA-seq may uncover other avenues of study beyond *Ccl7*, albeit producing the most significant results thus far. Further investigation of osteoclast markers and coupling factors may also identify mechanistic bridges. Further cellular and molecular characterization of the axial skeleton is also warranted to clarify why *Phlpp2* ablation preferentially enhances trabecular bone in the lumbar vertebrae. Moreover, LysM-Cre is not restricted to osteoclasts and targets other myeloid cells such as mature macrophages, granulocytes, and possibly some neuronal cells (46). Because *LysM-Cre* is a knock-in allele that reduces endogenous *Lyz2* expression and can yield incomplete recombination, employing complementary osteoclast-targeted drivers (such as *Ctsk-Cre*) or selective small-molecule PHLPP inhibitors in future studies will help confirm osteoclast-autonomous effects and evaluate therapeutic potential.

## 5. Conclusion

In conclusion, *Phlpp2* plays a major role in female bone remodeling exhibiting a compartment- and skeletal-site specific function in mice, regulating the balance between a “resorptive” osteoclast and a “secretory/coupling” osteoclast. Functionally, this regulation restrains cortical bone mass in the appendicular skeleton and trabecular bone mass in the lumbar vertebrae. Additionally, *Phlpp2* limits the expression of *Ccl7* by osteoclasts which may inhibit recruitment of osteoblast precursors to sites of remodeling. Future studies are needed to define the intracellular pathways through which PHLPP2 governs these site-specific remodeling responses and to elucidate the mechanisms underlying their female specificity.

## CRediT authorship contribution statement

**Ismael Y. Karkache:** Writing – original draft, conceptualization; data curation; formal analysis; investigation; methodology; validation; visualization. **Samuel Mitchell:** Writing – review and editing; data curation. **Mitchell J. Shimak:** Writing – review and editing; data curation. **Nole Robertson:** Writing – review and editing; data curation. **Emily Patterson:** Writing – review and editing; data curation. **Emily Chavez:** Writing – review and editing; data curation. Sydney Kiraguri: Writing – review and editing; data curation, formal analysis. **Elizabeth K. Vu:** Writing – review and editing; data curation. **Juan Abrahante Lloréns:** Writing – original draft (section 2.5), review and editing; data curation; formal analysis; resources. **Kim C. Mansky:** Writing – review and editing; supervision. **Elizabeth W. Bradley:** Writing – original draft, review and editing; conceptualization; funding acquisition; investigation; methodology; supervision.

## Acknowledgements

The authors thank and acknowledge Drs. Cathy Carlson, Dawn Lowe, Arin Ellingson, and Hai-Bin Ruan for their review and feedback of the described research, and Dr. Jinsha Koroth for technical assistance with Western blotting. The authors would like to thank the support from the Comparative Pathology Shared Resource, the Minnesota Dental Research Center for Biomaterials and Biomechanics, the University of Minnesota Genomics Core, and the Minnesota Supercomputing Institute (MSI). This work was made possible by research grants from the National Institute for Musculoskeletal, Arthritis, and Skin Diseases (R01 AR072634 to EWB), the MnDOCTR T32 (1T32DE036162 to EWB), and the University of Minnesota Board of Regents. These contents are solely the responsibility of the authors and do not necessarily represent the official views of the funding organizations. The study was conducted according to the guidelines of the University of Minnesota Institutional Animal Care and Use Committee (#2502-42847A approved on 04 July 2025). All data are contained within this manuscript and are available from the corresponding author upon reasonable request. Sequencing data from mice are deposited into the Gene Expression Omnibus (GEO accession numbers).

## References

1. Sims NA. Osteoclast-derived coupling factors: origins and state-of-play Louis V Avioli lecture, ASBMR 2023. J Bone Miner Res. 2024 Sep 26;39(10):1377–1385. doi: 10.1093/jbmr/zjae110. PMID: 38990205; PMCID: PMC11425696.

2. Kim MY, Lee K, Shin HI, Lee KJ, Jeong D. Metabolic activities affect femur and lumbar vertebrae remodeling, and anti-resorptive risedronate disturbs femoral cortical bone remodeling. Exp Mol Med. 2021 Jan;53(1):103–114. doi: 10.1038/s12276-020-00548-w. Epub 2021 Jan 12. PMID: 33436949; PMCID: PMC8080628.

3. Henschke F, Pesch HJ. Spongiosastruktur von Lendenwirbelkörpern und Schenkelhals Vergleichende Analyse des altersabhngigen Umbaues [The structure of the spongy bone in lumbar vertebrae and the neck of the femur. A comparative analysis of the age-dependent remodelling process (author’s transl)]. Microsc Acta Suppl. 1980;Suppl 4:124–8. German. PMID: 6995796.

4. de Oliveira AC, Macedo AP, Shimano AC. Effects of Cannabidiol on Bone Quality in Ovariectomized Rats. Calcif Tissue Int. 2024 Nov;115(5):700–711. doi: 10.1007/s00223-024-01281-6. Epub 2024 Sep 9. PMID: 39245783.

5. Palepu V, Rayaprolu SD, Nagaraja S. Differences in Trabecular Bone, Cortical Shell, and Endplate Microstructure Across the Lumbar Spine. Int J Spine Surg. 2019 Aug 31;13(4):361–370. doi: 10.14444/6049. PMID: 31531286; PMCID: PMC6724757.

6. Ott SM. Cortical or Trabecular Bone: What’s the Difference? Am J Nephrol. 2018;47(6):373–375. doi: 10.1159/000489672. Epub 2018 May 22. PMID: 29788030.

7. Karkache IY, Damodaran JR, Molstad DHH, Bradley EW. Serine/threonine phosphatases in osteoclastogenesis and bone resorption. Gene. 2021 Mar 1;771:145362. doi: 10.1016/j.gene.2020.145362. Epub 2020 Dec 16. PMID: 33338510; PMCID: PMC8204919.

8. Grzechnik AT, Newton AC. PHLPPing through history: a decade in the life of PHLPP phosphatases. Biochem Soc Trans. 2016 Dec 15;44(6):1675–1682. doi: 10.1042/BST20160170. PMID: 27913677; PMCID: PMC5783572.

9. Leslie VS, Haydee T, Jennifer W. Exploring the potential of PHLPP inhibitors for osteoarthritis treatment. Innov Aging. 2023 Dec 21;7(1):972–973. doi: 10.1093/geroni/igad104.3125.

10. Bradley EW, Carpio LR, Westendorf JJ. Histone deacetylase 3 suppression increases PH domain and leucine-rich repeat phosphatase (Phlpp)1 expression in chondrocytes to suppress Akt signaling and matrix secretion. J Biol Chem. 2013;288(14):9572–82. Epub 2013/02/15. doi: 10.1074/jbc.M112.423723. PubMed PMID: 23408427; PMCID: PMC3617261.

11. Karkache IY, Molstad DH, Vu E, Jensen ED, Bradley EW. Phlpp1 Expression in Osteoblasts Plays a Modest Role in Bone Homeostasis. JBMR Plus. 2023;7(12):e10806. Epub 2023/12/22. doi: 10.1002/jbm4.10806. PubMed PMID: 38130760; PMCID: PMC10731110.

12. Mattson AM, Begun DL, Molstad DHH, et al. Deficiency in the phosphatase PHLPP1 suppresses osteoclast-mediated bone resorption and enhances bone formation in mice. J Biol Chem. 2019;294(31):11772-11784. doi: 10.1074/jbc.RA119.007660.

13. Yan Y, Krecke KN, Bapat AS, Yang T, Lopresti MW, Mashek DG, Kelekar A. Phosphatase PHLPP2 regulates the cellular response to metabolic stress through AMPK. Cell Death Dis. 2021 Oct 4;12(10):904. doi: 10.1038/s41419-021-04196-4. PMID: 34608126; PMCID: PMC8490465.

14. Li J, Jiang Y, Chen G. PHLPP2 expression and its clinical significance in multiple myeloma. Mol Clin Oncol. 2026 Sep 30;25(5):68. doi: 10.3892/mco.2026.2977. PMID: 42923862; PMCID: PMC13688292.

15. Weaver SR, Arnold KM, Peralta-Herrera E, Oviedo M, Zars EL, Bradley EW, Westendorf JJ. Postnatal deletion of Phlpp1 in chondrocytes delays post-traumatic osteoarthritis in male mice. Osteoarthr Cartil Open. 2024 Mar 5;7(1):100525. doi: 10.1016/j.ocarto.2024.100525.

16. Weaver SR, Peralta-Herrera E, Torres HM, Jessen E, Bradley EW, Westendorf JJ. Phlpp1 alters the murine chondrocyte phospho-proteome during endochondral bone formation. Bone. 2024 Dec;189:117265. doi: 10.1016/j.bone.2024.117265. Epub 2024 Sep 29. PMID: 39349089; PMCID: PMC11549792.

17. Almeida M, Laurent MR, Dubois V, Claessens F, O’Brien CA, Bouillon R, Vanderschueren D, Manolagas SC. Estrogens and Androgens in Skeletal Physiology and Pathophysiology. Physiol Rev. 2017;97(1):135–87. Epub 2016/11/04. doi: 10.1152/physrev.00033.2015. PubMed PMID: 27807202; PMCID: PMC5539371.

18. Lana LC, Hatsukano T, Sano K, Nakata M, Ogawa S. Sex and age differences in the distribution of estrogen receptors in mice. Neurosci Lett. 2023;793:136973. Epub 2022/11/23. doi: 10.1016/j.neulet.2022.136973. PubMed PMID: 36414134.

19. Campesi I, Marino M, Montella A, Pais S, Franconi F. Sex Differences in Estrogen Receptor alpha and beta Levels and Activation Status in LPS-Stimulated Human Macrophages. J Cell Physiol. 2017;232(2):340–5. Epub 2016/10/31. doi: 10.1002/jcp.25425. PubMed PMID: 27171902.

20. Keselman A, Fang X, White PB, Heller NM. Estrogen Signaling Contributes to Sex Differences in Macrophage Polarization during Asthma. J Immunol. 2017;199(5):1573–83. Epub 2017/08/02. doi: 10.4049/jimmunol.1601975. PubMed PMID: 28760880; PMCID: PMC5576568.

21. Rubitschung K, Sherwood A, Kapadia R, Xi Y, Hajibeigi A, Rubinow KB, Zerwekh JE, Öz OK. Aromatase deficiency in transplanted bone marrow cells improves vertebral trabecular bone quantity, connectivity, and mineralization and decreases cortical porosity in murine bone marrow transplant recipients. PLoS One. 2024 Feb 5;19(2):e0296390. doi: 10.1371/journal.pone.0296390. PMID: 38315701; PMCID: PMC10843046.

22. Jakob F, Siggelkow H, Homann D, Kohrle J, Adamski J, Schutze N. Local estradiol metabolism in osteoblast-and osteoclast-like cells. J Steroid Biochem Mol Biol. 1997;61(3-6):167–74. Epub 1997/04/01. PubMed PMID: 9365187

23. Puri T, Frost ML, Curran KM, Siddique M, Moore AE, Cook GJ, Marsden PK, Fogelman I, Blake GM. Differences in regional bone metabolism at the spine and hip: a quantitative study using (18)F-fluoride positron emission tomography. Osteoporos Int. 2013;24(2):633–9. Epub 2012/05/15. doi: 10.1007/s00198-012-2006-x. PubMed PMID: 22581294.

24. Bruker Micro-CT. Morphometric parameters measured by Skyscan™ CT-analyser software. Manual.

25. Bouxsein, M. L.; Boyd, S. K.; Christiansen, B. A.; Guldberg, R.E.; Jepsen, K. J.; Müller, R. Guidelines for assessment of bone microstructure in rodents using micro-computed tomography. J Bone Miner Res. 2010, 25(7), 1468–86. doi: 10.1002/jbmr.141. PMID: 20533309.

26. Dempster DW, Compston JE, Drezner MK, Glorieux FH, Kanis JA, Malluche H, Meunier PJ, Ott SM, Recker RR, Parfitt AM. Standardized nomenclature, symbols, and units for bone histomorphometry: a 2012 update of the report of the ASBMR Histomorphometry Nomenclature Committee. J Bone Miner Res. 2013 Jan;28(1):2–17. doi: 10.1002/jbmr.1805. PMID: 23197339; PMCID: PMC3672237.

27. Hanson MK, Karkache IY, Molstad DHH, Norton AA, Mansky KC, Bradley EW. Phlpp1 is induced by estrogen in osteoclasts and its loss in Ctsk-expressing cells does not protect against ovariectomy-induced bone loss. PLoS One. 2021 Jun 18;16(6):e0251732. doi: 10.1371/journal.pone.0251732. PMID: 34143773; PMCID: PMC8213150.

28. Zhang Y, Parmigiani G, Johnson WE. ComBat-seq: batch effect adjustment for RNA-seq count data. NAR Genom Bioinform. 2020 Sep;2(3):lqaa078. doi: 10.1093/nargab/lqaa078. Epub 2020 Sep 21. PMID: 33015620; PMCID: PMC7518324.

29. Baller J, Kono T, Herman A, Zhang Y. CHURP: A Lightweight CLI Framework to Enable Novice Users to Analyze Sequencing Datasets in Parallel. In Practice and Experience in Advanced Research Computing 2019: Rise of the Machines (learning) (PEARC ’19). Association for Computing Machinery, New York, NY, USA, Article 96, 1–5 (2019). 10.1145/3332186.3333156

30. Kim JH, Kim K, Kim I, Seong S, Che X, Choi JY, Koh JT, Kim N. The MCP-3/Ccr3 contributes to increased bone mass by affecting osteoblast and osteoclast differentiation. Exp Mol Med. 2024 Nov;56(11):2465–2474. doi: 10.1038/s12276-024-01344-6. Epub 2024 Nov 1. PMID: 39482538; PMCID: PMC11612511.

31. Wolfe MS, Klein L. Sex differences in absolute rates of bone resorption in young rats: appendicular versus axial bones. Calcif Tissue Int. 1996;59(1):51–7. Epub 1996/07/01. doi: 10.1007/s002239900085. PubMed PMID: 8661985.

32. Podenphant J, Engel U. Regional variations in histomorphometric bone dynamics from the skeleton of an osteoporotic woman. Calcif Tissue Int. 1987;40(4):184–8. Epub 1987/04/01. doi: 10.1007/BF02556619. PubMed PMID: 3107770.

33. Farr JN, Khosla S. Skeletal changes through the lifespan--from growth to senescence. Nat Rev Endocrinol. 2015;11(9):513–21. Epub 2015/06/03. doi: 10.1038/nrendo.2015.89. PubMed PMID: 26032105; PMCID: PMC4822419.

34. Ostojic Z, Cvijanovic O, Bobinac D, Zoricic S, Sosa I, Maric I, Crncevic-Orlic Z, Mihelic R, Ostojic L, Petrovic P. Age-related and gender-related differences between human vertebral and iliac crest bone--a histomorphometric study on the population of the Mediterranean Coast of Croatia. Coll Antropol. 2006;30(1):49–54. Epub 2006/04/19. PubMed PMID: 16617575.

35. Thomsen JS, Jensen MV, Niklassen AS, Ebbesen EN, Bruel A. Age-related changes in vertebral and iliac crest 3D bone microstructure--differences and similarities. Osteoporos Int. 2015;26(1):219–28. Epub 2014/08/29. doi: 10.1007/s00198-014-2851-x. PubMed PMID: 25164697.

36. Riggs BL, Wahner HW, Melton LJ, 3rd, Richelson LS, Judd HL, Offord KP. Rates of bone loss in the appendicular and axial skeletons of women. Evidence of substantial vertebral bone loss before menopause. J Clin Invest. 1986;77(5):1487–91. Epub 1986/05/01. doi: 10.1172/JCI112462. PubMed PMID: 3700651; PMCID: PMC424550.

37. Riggs BL, Wahner HW, Dunn WL, Mazess RB, Offord KP, Melton LJ, 3rd. Differential changes in bone mineral density of the appendicular and axial skeleton with aging: relationship to spinal osteoporosis. J Clin Invest. 1981;67(2):328–35. Epub 1981/02/01. doi: 10.1172/JCI110039. PubMed PMID: 7462421; PMCID: PMC370572.

38. Riggs BL, Wahner HW, Seeman E, Offord KP, Dunn WL, Mazess RB, Johnson KA, Melton LJ, 3rd. Changes in bone mineral density of the proximal femur and spine with aging. Differences between the postmenopausal and senile osteoporosis syndromes. J Clin Invest. 1982;70(4):716–23. Epub 1982/10/01. doi: 10.1172/jci110667. PubMed PMID: 7119111; PMCID: PMC370279.

39. Yang H, Jian L, Jin Q, Xia K, Cai-Ru W, Jun S, Chen H, Wei W, Ben-Jing S, Shi-Hong L, Shi-Wei L, Juan W, Wei Z. CCL7 playing a dominant role in recruiting early OCPs to facilitate osteolysis at metastatic site of colorectal cancer. Cell Commun Signal. 2022 Jun 17;20(1):94. doi: 10.1186/s12964-022-00867-7. PMID: 35715847; PMCID: PMC9205124.

40. Barak MM. Cortical and Trabecular Bone Modeling and Implications for Bone Functional Adaptation in the Mammalian Tibia. Bioengineering. 2024; 11(5):514. doi: 10.3390/bioengineering11050514

41. Li J, Bao Q, Chen S, Liu H, Feng, J, Qin H, Li A, Liu D, Shen Y, Zhao, Y, Zong Z. (2017), Different bone remodeling levels of trabecular and cortical bone in response to changes in Wnt/β-catenin signaling in mice. J. Orthop. Res., 35: 812–819. doi: 10.1002/jor.23339

42. Manolagas SC, O’Brien CA, Almeida M. The role of estrogen and androgen receptors in bone health and disease. Nat Rev Endocrinol. 2013 Dec;9(12):699–712. doi: 10.1038/nrendo.2013.179. Epub 2013 Sep 17. PMID: 24042328; PMCID: PMC3971652.

43. Keaveny TM, McClung MR, Genant HK, Zanchetta JR, Kendler D, Brown JP, Goemaere S, Recknor C, Brandi ML, Eastell R, Kopperdahl DL, Engelke K, Fuerst T, Radcliffe HS, Libanati C. Femoral and vertebral strength improvements in postmenopausal women with osteoporosis treated with denosumab. J Bone Miner Res. 2014 Jan;29(1):158–65. doi: 10.1002/jbmr.2024. PMID: 23794225; PMCID: PMC4238810.

44. Burkard D, Beckett T, Kourtjian E, Messingschlager C, Sipahi R, Padley M, Stubbart J. Effects of bone remodeling agents following teriparatide treatment. Osteoporos Int. 2018 Jun;29(6):1351–1357. doi: 10.1007/s00198-018-4434-8. Epub 2018 Mar 14. PMID: 29541794.

45. Kim HN, Ponte F, Nookaew I, Ucer Ozgurel S, Marques-Carvalho A, Iyer S, Warren A, Aykin-Burns N, Krager K, Sardao VA, Han L, de Cabo R, Zhao H, Jilka RL, Manolagas SC, Almeida M. Estrogens decrease osteoclast number by attenuating mitochondria oxidative phosphorylation and ATP production in early osteoclast precursors. Sci Rep. 2020 Jul 20;10(1):11933. doi: 10.1038/s41598-020-68890-7. PMID: 32686739; PMCID: PMC7371870.

46. Fouda AY, Xu Z, Narayanan SP, Caldwell RW, Caldwell RB. Utility of LysM-cre and Cdh5-cre Driver Mice in Retinal and Brain Research: An Imaging Study Using tdTomato Reporter Mouse. Invest Ophthalmol Vis Sci. 2020 Mar 9;61(3):51. doi: 10.1167/iovs.61.3.51. PMID: 32232350; PMCID: PMC7405957.

