## Supplemental figures S1, S2, and S3 for "*Phlpp2* Deletion Enhances Long Bone Osteoclastogenesis and Cortical Bone in Female Mice"

**Supplemental Figure 1: Additional cortical/trabecular parameters measured.** In addition to the major parameters used to assess bone mass via micro-CT, we measured endosteal (Es., A) and Periosteal (Ps., B) perimeters and closed cortical porosity (Cl.Ct.Po., C) for our cortical ROI, as well as femur length (D), connectivity density (Conn.Dn, E) and bone mineral density (BMD, F). We noted no significant differences in these parameters in any of our groups. P-values calculated from Student’s T-test are displayed.

**Supplemental Figure 2: Ablation of Phlpp2 in osteoclasts enhances trabecular bone and BMD in female mice.** We assessed the bone parameters of the L5 vertebral body in our Phlpp2 cKO mice and sex-matched control littermates. A-B) Representative reconstructions of the L5 vertebral body in our control and cKO female mice. Scale bar is 250 microns. C-F) Via micro-CT, we assessed cortical area per tissue area and thickness within cortical C-D) as well as bone volume per total volume and thickness within trabecular bone E-F) of the L5 vertebral bodies of our mice. G-I) For trabecular bone, trabecular number (Tb.N), trabecular separation (Tb.Sp), and connectivity density (Conn.Dn) was also measured. J) Bone mineral density of the L5 vertebral cortex. P-values calculated from Student’s T-test are displayed.

**Supplemental Figure 3:** Raw images of Western targets for A) Phlpp2, B) Phospho-Ser473 Akt1, C) Akt1, D) Phospho-Erk1/2, E) Erk1/2, and F) Histone 3.

**Figure S1:**

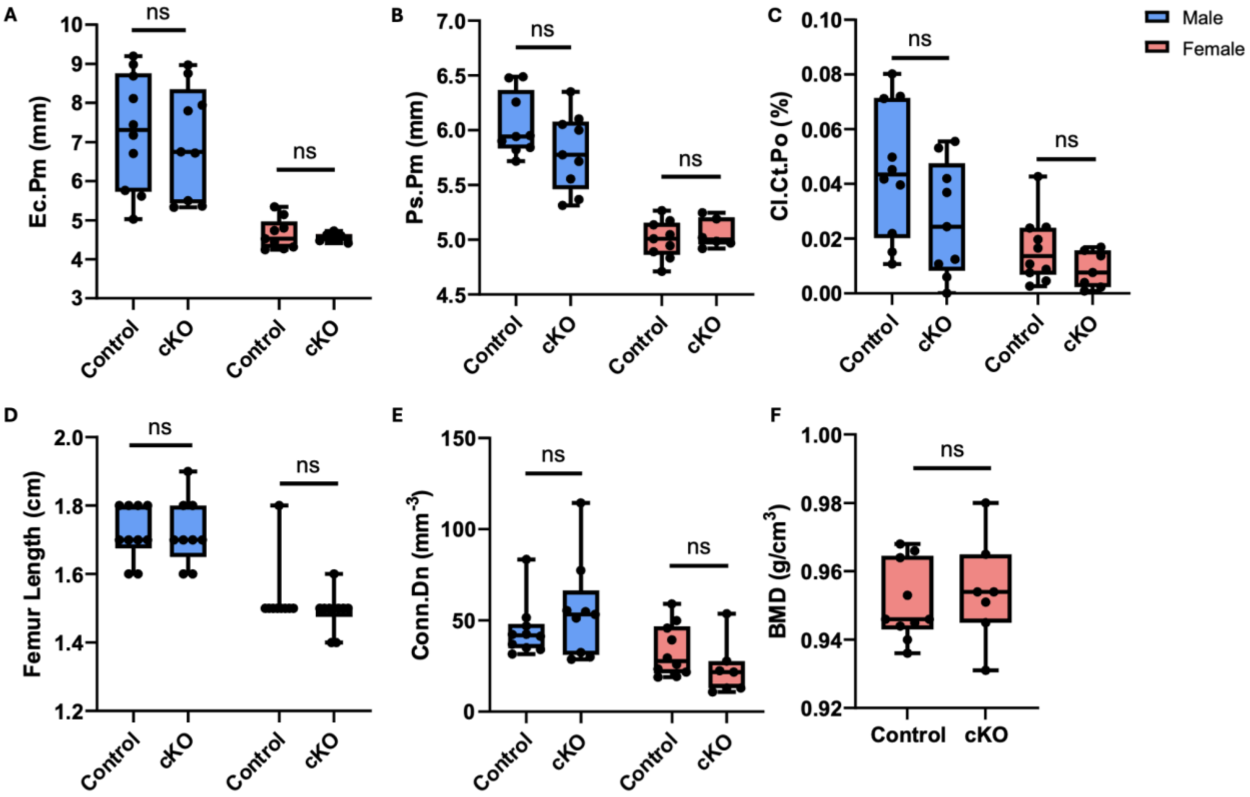

### Figure S2:

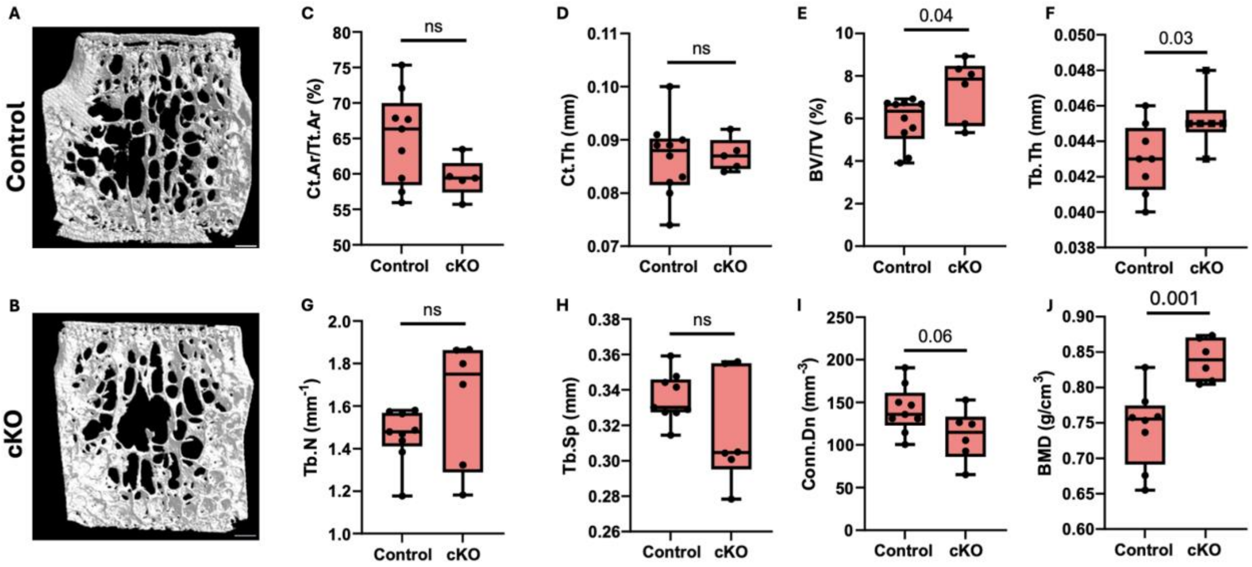


### Figure S3:

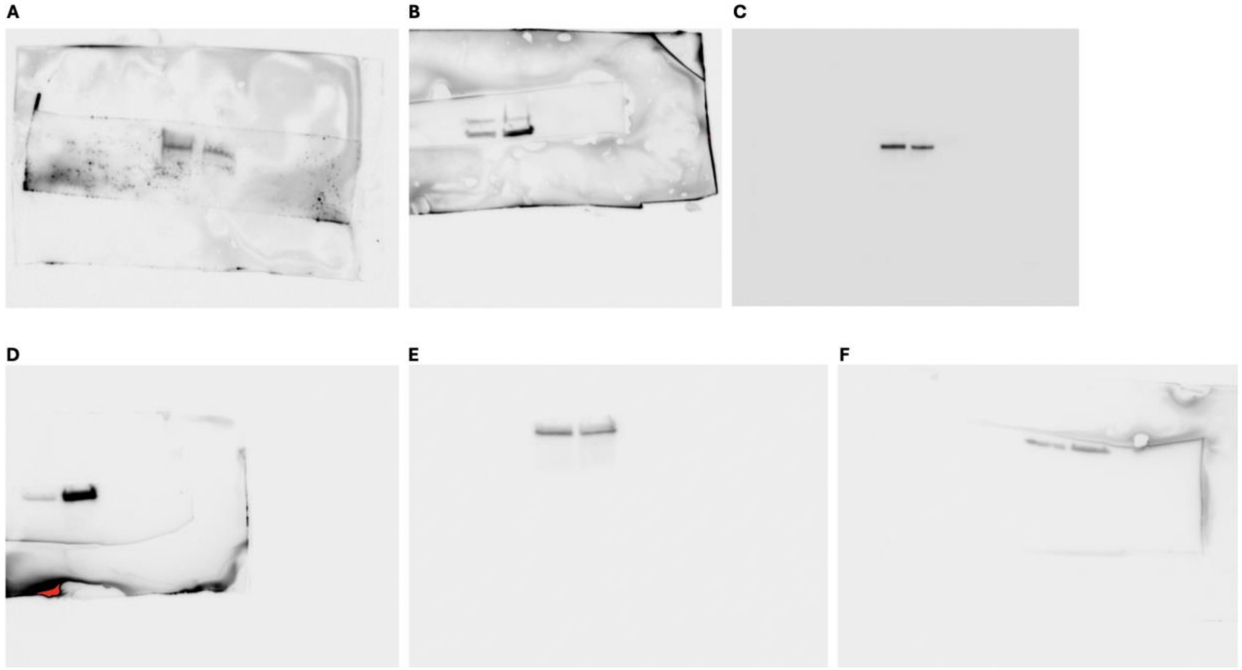
